# Blue light inhibits methanogenesis and the growth of methylotrophic archaea

**DOI:** 10.64898/2026.12.11.773364

**Authors:** Cesar Ivan Ovando-Ovando, María Isabel Martínez-Rugerio, Kelly Gomez-Campo, Michel Geovanni Santiago-Martínez

**Affiliations:** Department of Molecular and Cell Biology, The University of Connecticut (UConn), Storrs, Connecticut, 06269, USA; Helmholtz-Institute for Functional Marine Biodiversity at the University of Oldenburg (HIFMB), Im Technologiepark 5, 26129, Oldenburg, Germany; Alfred Wegener Institute, Helmholtz-Centre for Polar and Marine Research (AWI), Bremerhaven, Germany; Institute for Chemistry and Biology of the Marine Environment (ICBM)

**Author notes:** Corresponding authors. CIO-O; MGS-M.

**Keywords:** methanogen, methanogenesis, light, illumination, blue-light, photoperiod, near-infrared, photo-acclimatation

## Abstract

Visible light affects organisms across the tree of life, but the mechanisms by which it inhibits the growth of methanogenic archaea remain unclear. Here, we used the model methanogenic archaeon *Methanosarcina acetivorans* to investigate how visible light affects growth and the production of methane and carbon dioxide during methylotrophic methanogenesis. Visible light altered growth dynamics and gas production rates, with blue light exerting the strongest inhibitory effect. Blue light exposure significantly slowed growth and reduced gas production rates, while final biomass and gas yields remained largely unchanged. Prior exposure to near-infrared light partially mitigated blue-light inhibition, suggesting interactions between photo-acclimation and stress-response pathways. Transcriptomic analyses showed that visible light, particularly blue light, affected the expression of genes associated with oxidative and redox stress responses, cofactor F_420_-dependent enzymes, one-carbon metabolism, and DNA repair. These findings provide new insights into light-dependent regulation of methanogenesis and energy metabolism of non-photosynthetic archaea.

## INTRODUCTION

Sunlight has been documented to affect organisms across the tree of life, influencing the growth and physiology of both photosynthetic and non-photosynthetic organisms. In non-photosynthetic microorganisms, light regulates diverse cellular processes. For example, light at 462 nm controls motility and biofilm formation in the bacterium *Acinetobacter baumannii* (*1*), whereas photosynthetically active radiation 400-700 nm (PAR) inhibits the growth of several methanogenic archaea (methanogens). It has been shown that multiple species of methanogens, such as *Methanobacterium thermoautotrophicum*, *Methanobacterium thermoautotrophicum*, *Methanosarcina acetivorans*, *Methanococcus voltae*, and *Methanomicrobium mobile*, are sensitive to visible light, which limits their growth (*2*). Despite these observations, the effects of PAR, daily light dose (DLD), exposure regime and wavelength on methanogenesis and the physiology of methanogens remain poorly understood. This knowledge gap limits our understanding of how light influences anaerobic carbon cycling and microbial energy conservation.

Methanogens are key contributors to anaerobic carbon turnover and the production of greenhouse gases. Methanogens conserve energy through methanogenesis and play fundamental roles in nutrient transformation in both natural and engineered environments, including anaerobic bioreactors used for biogas production (*3*). During methylotrophic methanogenesis, methanol serves as both an electron donor and an electron acceptor. Oxidation of a fraction of the substrate to carbon dioxide (CO_2_) generates the reducing equivalents required for the reduction of the remaining methyl groups to methane (CH_4_) (*4*). The overall catabolic stoichiometry predicts that four molecules of methanol yield three molecules of CH_4_ and one molecule of CO_2_ (*5–7*). Consequently, methylotrophic methanogenesis directly contributes to the production of both greenhouse gases, linking microbial energy conservation to global carbon cycling (*8*).

Understanding the environmental factors that regulate methanogenesis is essential, given its ecological and biogeochemical significance. Among these factors, light exposure is particularly relevant, as its inhibitory effects on the growth and metabolism of methanogens have long been recognized, making darkness an important condition for optimal cultivation (*2*). Among methanogens, *Methanosarcina acetivorans* is particularly well-suited model system for investigating the physiological effects of light because of its ecological relevance and metabolic versatility. Unlike many methanogens that primarily use H_2_ and CO_2_, *M. acetivorans* can grow on acetate and a broad range of methylated compounds. This archaeon inhabits shallow coastal sediments (*9*) and has been detected near the surface of microbial mats (*10*), where it coexists with photosynthetic microorganisms and may experience recurring exposure to visible, blue, and far-red wavelengths (*11–13*). In microbial mats, shorter visible wavelengths (400–550 nm) can be strongly attenuated within the upper 2 mm, whereas red and near-infrared (NIR) radiation penetrate to greater depth (*14*).

The presence of *M. acetivorans* in light-exposed environments raises an apparent paradox: methanogens appear sensitive to light, yet they persist in habitats where light exposure may be unavoidable. Environmental observations further suggest that illumination may influence methane cycling *in situ*. Long-term mesocosm experiments recorded methane emissions that were two to three times higher at night than during the day, suggesting that sunlight is a factor influencing methane metabolism (*15*). However, methane emission patterns remain inconsistent across ecosystems. Higher nighttime emissions have been reported in experimentally warmed ponds (*15*), whereas natural lakes have shown greater daytime emissions (*16*). These contrasting observations highlight the need to distinguish between methane production, consumption, and release when interpreting environmental measurements.

The complexity of these observations is further illustrated by studies of mixed microbial communities. Blue LED illumination has enhanced methane production in thermophilic anaerobic digesters operated at 55 °C (*3*) and ammonia-stressed anaerobic consortia, with responses varying among wavelengths (*17*). In contrast, reduced methane production in flooded soils has been attributed to competition between phototrophic microorganisms and methanogens for available substrates (*18*). These findings suggest that the direction and magnitude of the response to light depend on the biological system and exposure conditions, highlighting the importance of distinguishing direct effects on methanogens from effects mediated by microbial interactions.

Overall, these observations highlight the need to disentangle the direct physiological effects of light on methanogens from responses mediated by microbial communities. Here, we investigated how light exposure affects growth, gas production, and cellular physiology during methylotrophic methanogenesis in *Methanosarcina acetivorans*. We tested three physiological hypotheses: (H1) inhibition increases with daily photon dose; (H2) at an equal daily photon dose, continuous illumination causes greater inhibition than a light–dark photoperiod; and (H3) inhibition depends on wavelength, with blue light producing stronger effects than red or near-infrared light. We evaluated these hypotheses using growth and gas-production kinetics across the corresponding illumination treatments. We further examined the hypothesis (H4) that coenzyme F_420_ contributes to blue-light sensitivity as a candidate chromophore, using UV–Vis spectroscopy to assess spectral correspondence and RNA-seq to characterize associated changes in energy metabolism and stress-response pathways.

## RESULTS

### Cell density modulates sensitivity to visible light

To evaluate the effect of light exposure on growth and methylotrophic methanogenesis, *M. acetivorans* C2A cultures were exposed to a range of daily light dose (DLD) within the visible spectrum (400-700 nm) under a photoperiod of 12 h light/12 h dark that simulated day/night cycles. Cultures were incubated at 28 °C without agitation. The temperature was monitored and kept stable during the experiments.

We first evaluated how initial cell density influences growth, methanogenesis and the response to photosynthetically active radiation (PAR) (Figure S1). Under low-light conditions (LL= 1.3 mol·m^-2^·day^-1^) with a 12 h light/12 h dark photoperiod, no statistically significant differences in doubling time or lag phase were observed across the initial optical densities at 600 nm (OD_600_I) tested, when compared with the dark control (DC). Conversely, high-light conditions (HL= 8.2 mol·m^-2^·day^-1^) significantly affected growth dynamics. Doubling time was significantly altered at an OD_600_I of 0.025 and 0.05, as well as lag phase In contrast, cultures inoculated at an OD_600_I of 0.1 showed no significant changes in any of the growth parameters evaluated under the same light intensity (Figure S3, Panels A, D and G, Table S1).

High-light (HL) treatment significantly influenced the maximum rates of CH_4_ at all densities evaluated and CO_2_ production at CO_2_ at 0.025 and 0.10. Conversely, LL treatment did not produce significant changes in these parameters at OD_600_I values of 0.10 and 0.05. However, a significant effect was observed at an OD_600_I of 0.025 where the maximum production rates of CH_4_ and CO_2_ were reduced by half without any alteration to the doubling time or lag phase (Figure S3H and S3I; Table S1). Therefore, we selected an OD_600_I of 0.025 for subsequent experiments because it provided the optimal condition for detecting the inhibitory effects of light on cell growth and gas production during methylotrophic methanogenesis by *M. acetivorans*.

### Light exposure regime modulates PAR inhibition of growth and methylotrophic methanogenesis at matched daily light doses

To evaluate the effect of PAR exposure duration on growth and methanogenesis, *M. acetivorans* cultures were exposed to different DLD, either under a 12 h light/12 h dark photoperiod or under continuous regime of light exposure.

In most conditions, growth followed a typical sigmoidal pattern (Figure 1). PAR exposure triggered an increase in the lag phase. However, under continuous exposure in the LL (1.3 mol·m^-2^·day^-1^) treatment, cell growth accelerated (∼17 h compared to DC). High-light treatment (8.2 mol·m^-2^·day^-1^) significantly prolonged the lag phase under both exposure regimens, whereas super-light conditions (SL; 19.1 mol·m^-2^·day^-1^) prolonged the lag phase only under the 12 h light/12 h dark photoperiod (Table S2). Under the 12 h light/12 h dark photoperiod, SL treatment substantially altered growth dynamics, resulting in slow growth that did not reach stationary phase within the 276-h observation period. In contrast, continuous SL exposure resulted in a complete inhibition of growth (Figure 1A-B). Doubling times did not differ significantly between LL and DC; whereas both HL and SL differed significantly from DC where doubling times could be estimated (Table S2). Notably, under HL, the doubling time was longer under the photoperiod than under continuous light exposure regime (27.5 versus 21.0 h). This pattern is consistent with a contribution of the higher peak photon flux density under the photoperiod (300 versus 95 µmol photons m^-2^·s^-1^). These observations suggest that daily photon dose alone does not explain the growth response and that the influence of exposure regime depends on light treatment.

**Figure 1.**
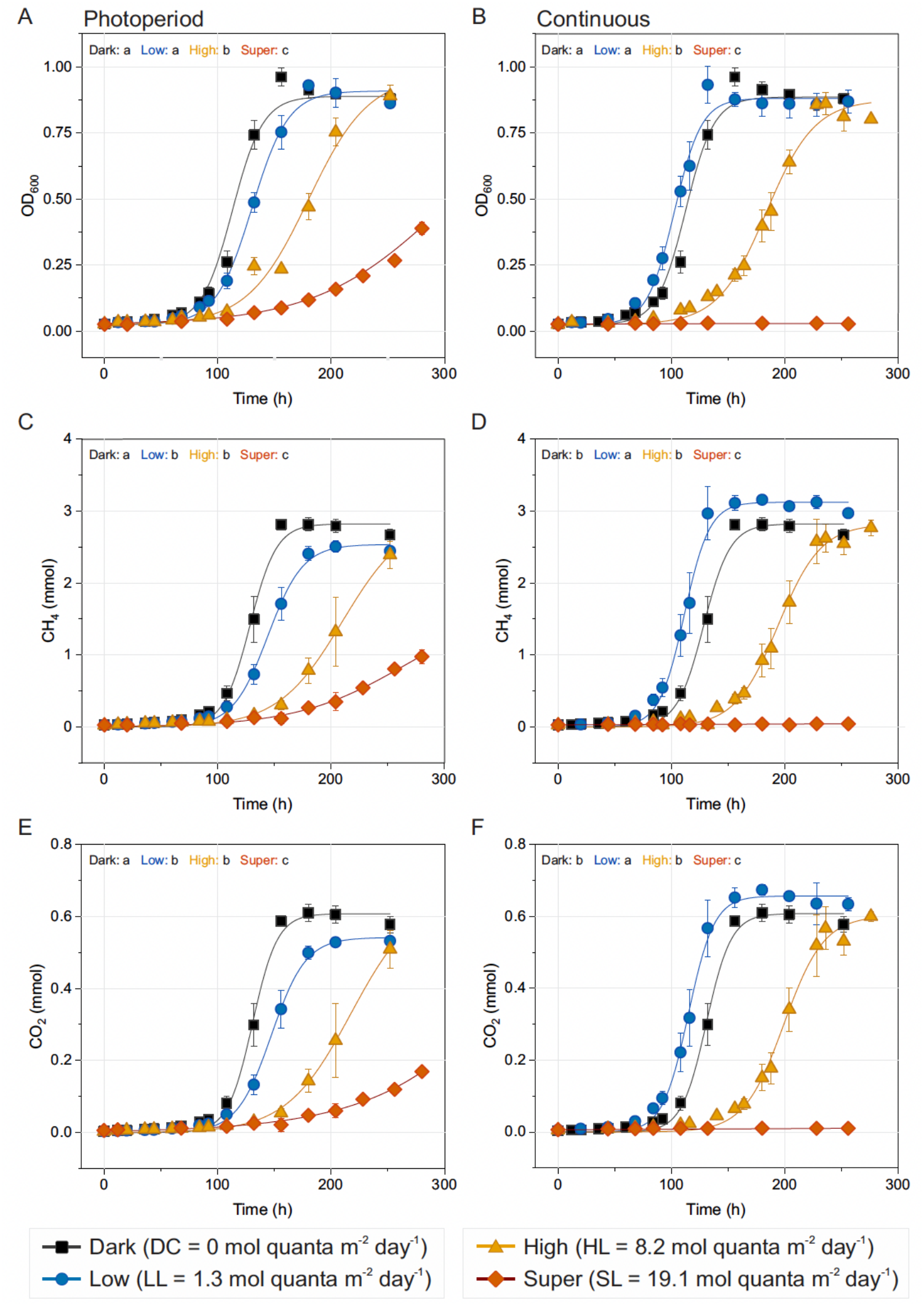
Effects of light exposure protocol and daily light dose on growth and gas production. Time courses of optical density at 600 nm (OD_600_), CH_4_ production, and CO_2_ production are shown for cultures maintained under photoperiod or continuous illumination in a 2 × 4 factorial design combining two exposure protocols and four light treatments. Data are presented as means ± standard deviation from three independent biological replicates (n = 3). Letters summarize treatment comparisons for doubling time (h) and total CH_4_ and CO_2_ production at 276 h, as indicated in the corresponding panels. Within each exposure protocol and response variable, treatments sharing a letter do not differ significantly according to Holm-adjusted comparisons (α = 0.05). Letters are not compared across exposure protocols and do not represent comparisons at individual time points. Statistical analysis used a factorial model including exposure protocol, light treatment, and their interaction, with the interaction evaluated before the main effects.

Furthermore, exposure to light also affected the production rates of CH_4_ and CO_2_, the two main products of methylotrophic methanogenesis. The exposure regime (photoperiod vs continuous) showed that photoperiod had a statistically significant effect on final CH_4_ and CO_2_ production, and this effect depended on light intensity. Under continuous illumination, the LL treatments stimulated total CH_4_ and CO_2_ production. In contrast, the SL treatments completely inhibited the production of both gases (Figure 1C-F).

We used RNA-seq analysis to evaluate the transcriptional response of *M. acetivorans* by comparing cultures grown under HL with a photoperiod against cultures grown in the dark (DC). Among the 365 genes included in the analyzed dataset, 267 genes (73.2%) exhibited lower expression, whereas 98 genes (26.8%) showed higher expression in HL versus DC (adjusted *p* < 0.05; | log_2_FC | > 1) (Figure 4).

Changes were observed in genes annotated in one-carbon metabolism, anabolism, and energy conversion during methylotrophic methanogenesis (Figure 6). The expression of *cdhA* and *cdhC*, encoding subunits of the CO dehydrogenase/acetyl-CoA synthase complex, decreased under HL, together with the gene encoding the accessory protein CooC. Likewise, 8 genes annotated as ATP synthase subunits, located between MA_RS21665 and MA_RS21700, exhibited lower expression.

The expression of copies of key genes associated with methanol metabolism showed contrasting responses, especially in the case of genes encoding methanol:coenzyme M methyltransferase (Mta) isoenzymes mtaCB1, mtaCB2, and mtaCB3. Higher expression was observed for *mtaB1* MA_RS02380 and *mtaC1* MA_RS02385. In contrast, other genes with the same annotations, *mtaB3* MA_RS08395 and *mtaC3* MA_RS08400, exhibited lower expression, as did *cmtM* MA_RS23770. A similar pattern was observed among genes encoding formylmethanofuran dehydrogenase (Fmd) subunits, relevant to the reversible reduction of CO₂ and methanofuran (MFR) to N-formylmethanofuran (formyl-MFR). The *fmd* genes MA_RS04335, MA_RS04340 and MA_RS04345 showed higher expression in HL, whereas MA_RS01630, MA_RS01635 and MA_RS01645 exhibited lower expression (Figure 4A).

Consistent with the cellular stress induced by HL treatment, several genes involved in DNA repair, recombination, and translation were upregulated. These included a gene encoding an endonuclease Q family protein (MA_RS03380), together with *uvrC* and *radA*. Higher expression was also observed for translation initiation factors. The largest positive expression change corresponded to MA_RS05725, annotated as gamma carbonic anhydrase (log_2_FC = 5.41; adjusted *p* = 3.26 × 10^-11^).Conversely, the largest negative expression change corresponded to MA_RS04415 (log₂FC = −8.95; adjusted *p* = 2.47 × 10^-21^), annotated as a uroporphyrinogen decarboxylase family protein but previously identified as a putative methylcobamide:CoM methyltransferase MT2 (*19*). MA_RS04425, encoding a RamA-like corrinoid protein reductive activase (ATP-dependent reductive activator of corrinoid methyltransferases), was also downregulated (log₂FC = −5.85; adjusted *p* = 7.30 × 10^-12^).

Lower transcript abundances were additionally observed for genes encoding CheA (MA_RS00065), a CheR-family methyltransferase (MA_RS00060), and CheB (MA_RS10360), with log₂FC values of −5.71, −3.44, and −1.42, respectively (all adjusted *p* < 0.005). MA_RS22945, encoding a CobW-family GTP-binding protein, and MA_RS22935, encoding a TCP-1/cpn60-family chaperonin, were strongly downregulated (log₂FC = −6.08 and −5.75, respectively; both adjusted *p* < 10^-13^). In contrast, genes encoding the thermosome α subunit MA_RS08715 and β subunits MA_RS00440 and MA_RS23065 were upregulated (log₂FC = 1.72, 1.41, and 1.53, respectively; all adjusted *p* < 0.05) Additionally, genes encoding flavodoxin family proteins, rubrerythrin, peroxiredoxin and thioredoxin TrxA exhibited lower expression. Finally, 53 genes were annotated as hypothetical proteins, of which 49 exhibited lower expression and four showed higher expression under HL conditions.

### Blue light, but not red light, inhibits growth and methanogenesis

We next examined whether the physiological response to light was wavelength dependent by comparing exposure to blue light (BL, 460 nm) and red light (RL, 630 nm) within PAR spectrum with exposure to near-infrared light (NIR, 860 nm), It should be noted that this falls outside the visible spectrum. For that reason, we were not able to quantify the daily light dose (DLD). BL and RL cultures were exposed to each wavelength at a daily photon dose of 1.3 mol·m^-2^·day^-1^ under either continuous illumination or a 12 h light/12 h dark photoperiod.

Under continuous blue light exposure, no growth or gas production was observed. In contrast, cultures exposed to BL under a 12 h light/12 h dark photoperiod remained capable of growth; however, both maximum biomass accumulation and lag phase duration were not significantly affected. The total CH_4_ and CO_2_ production in the BL treatments decreased by 25% and 18%, respectively, compared to DC. (Figure 2A, 2C, 2E; Table S3). Exposure to red light and infrared light did not affect growth or CO_2_ production; however, statistically significant differences were found between the IR and RL continuous in total CH_4_ production (Figure 2B, 2D, 2F; Table S3).

**Figure 2.**
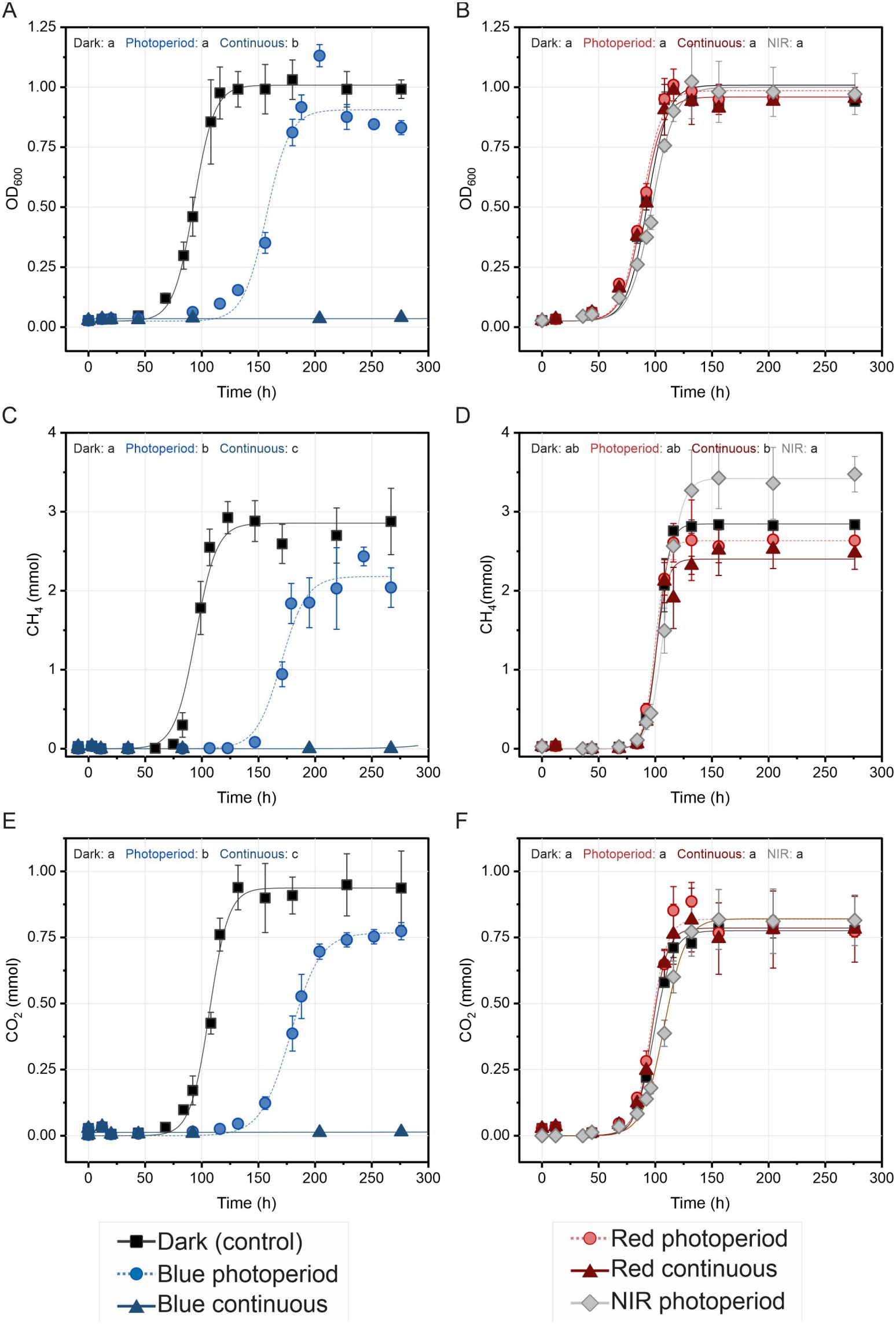
Effects of wavelength and light exposure protocol on growth and gas production. Time courses of optical density at 600 nm (OD_600_), CH_4_ production, and CO_2_ production are shown for the indicated light treatments. Each experiment followed a one-factor design, with treatment as the experimental factor. Lines and shaded bands represent the mean and ± standard deviation, respectively, from three independent biological replicates (n = 3). Letters summarize treatment comparisons for maximum OD_600_, total CH_4_ production, and total CO_2_ production in the corresponding panels. Within each experiment and response variable, treatments sharing a letter do not differ significantly according to one-way ANOVA followed by Tukey’s honestly significant difference (HSD) test (adjusted p < 0.05).

When comparing cultures exposed to blue light (BL) under a specific photoperiod with cultures in dark (DC), 189 genes (53.5%) showed higher expression, while 164 genes (46.5%) showed lower expression (adjusted *p* < 0.05; |log₂FC| > 1). Differences were observed in genes encoding redox-related proteins, components of energy metabolism and transcriptional regulators (Figure 3B).

**Figure 3.**
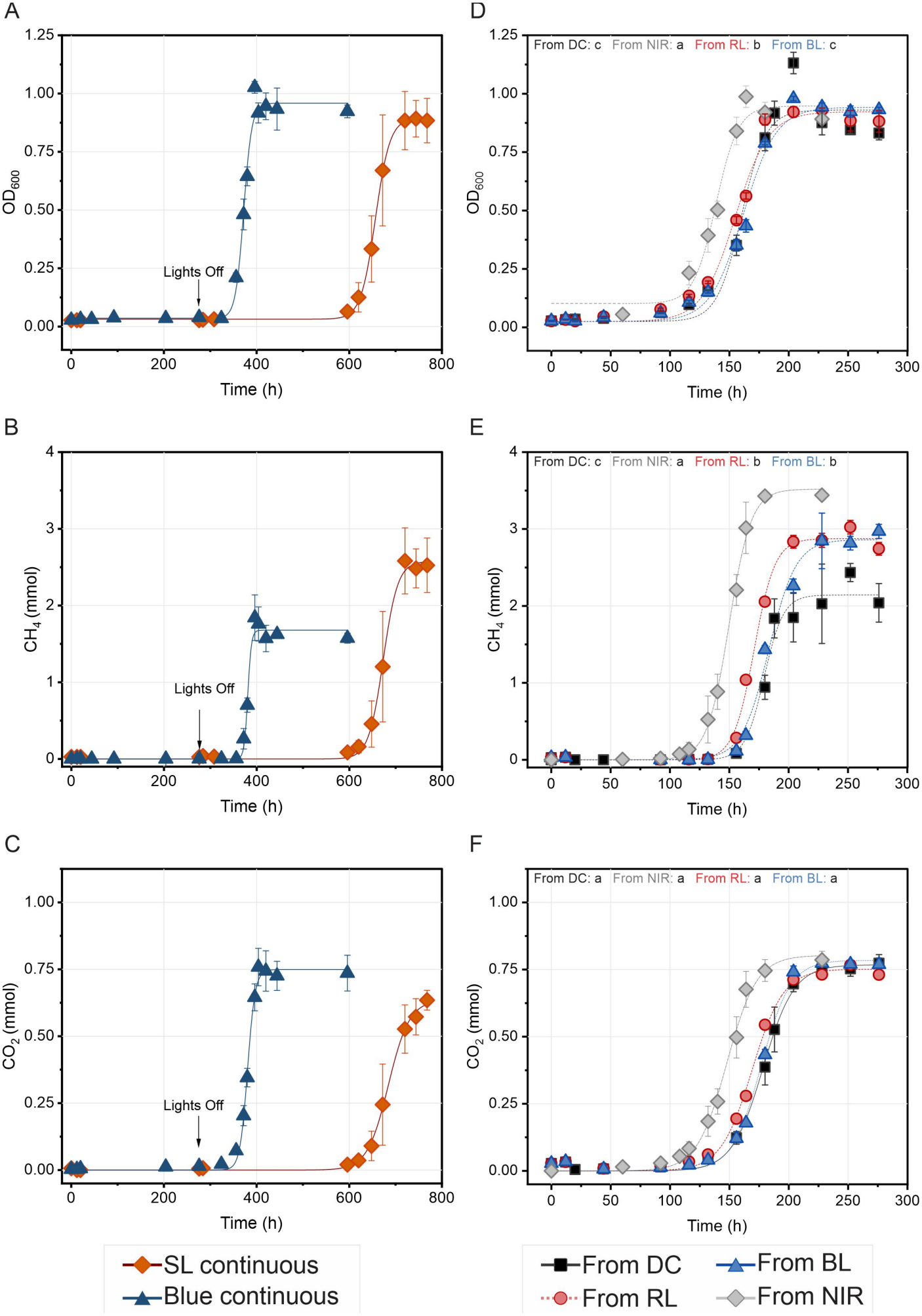
Recovery in dark and effects of wavelength preadaptation on growth and gas production. Panels A-C. Time courses of OD_600_, CH_4_ production, and CO_4_ production are shown for cultures transferred to darkness after exposure to blue or full-spectrum light. Time is expressed as the total elapsed time since the beginning of the experiment, including the initial light-exposure phase. Measurements were taken before and after the transition to darkness. Mean trajectories and ± standard deviation are superimposed. Panels D-F. Effects of wavelength preadaptation on growth and gas production during blue-light exposure following preadaptation to the indicated wavelengths. The experiment followed a one-factor design, with preadaptation treatment as the experimental factor. Data are presented as means ± standard deviation from three independent biological replicates (n = 3). Letters summarize treatment comparisons for lag time, total CH_4_ production, and total CO_2_ production, as indicated in the corresponding panels. For each response variable, means sharing at least one letter do not differ significantly, whereas means with no letters in common differ significantly according to one-way ANOVA followed by Tukey’s honestly significant difference (HSD) test (adjusted p < 0.05).

**Figure 4.**
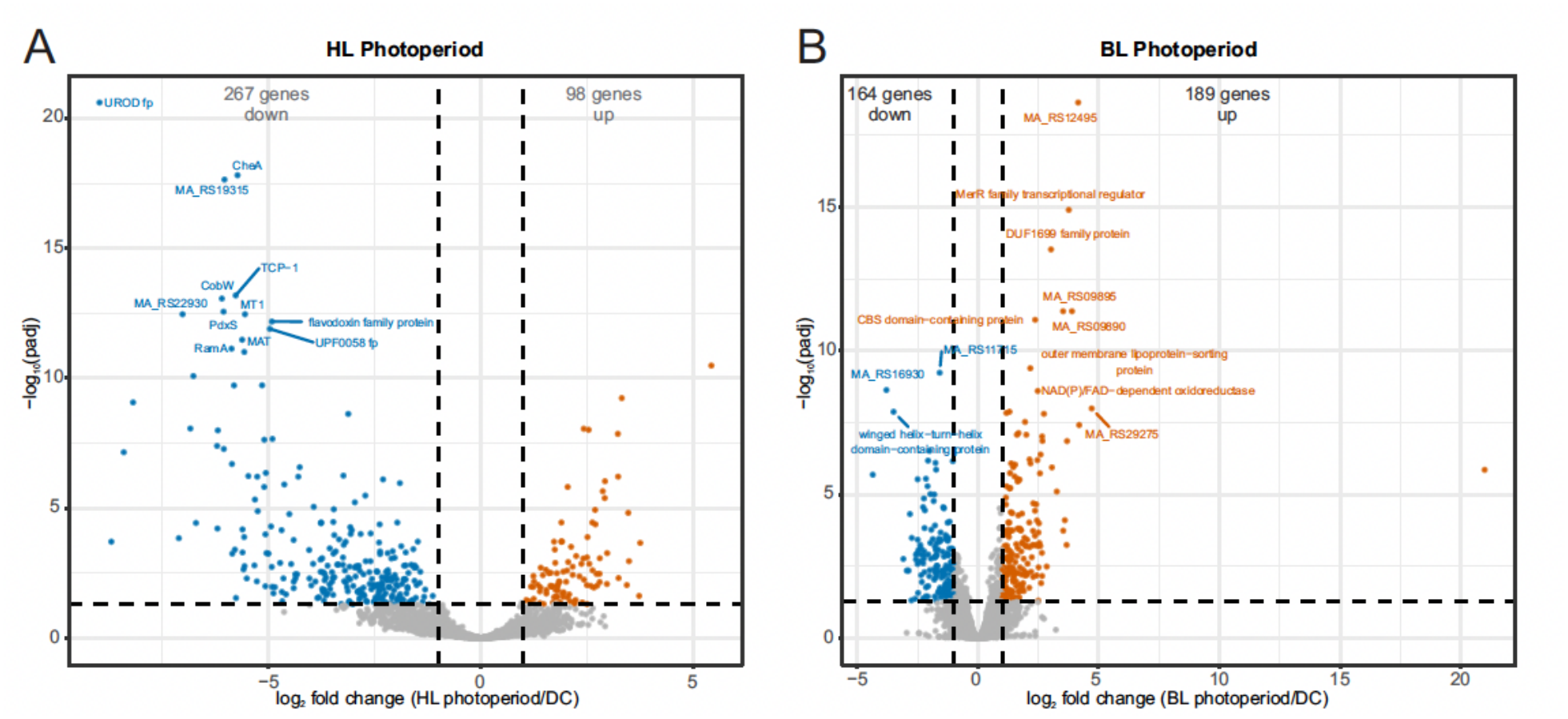
Differential gene expression in *Methanosarcina acetivorans* under high-light and blue-light photoperiods. Volcano plots show gene expression changes under (A) high-light (HL) and (B) blue-light (BL) conditions during a 12 h light/12 h dark photoperiod. Both treatments were compared with the same dark control, with all cultures maintained at 28 °C. Each point represents a protein-coding gene. The x-axis shows the log_2_ fold change relative to the dark control, and the y-axis shows −log_10_ of the Benjamini–Hochberg-adjusted P value. Positive and negative log_2_ fold changes indicate higher and lower expression under illumination, respectively. Using an adjusted P value < 0.05 and |log_2_ fold change| ≥ 1 as differential expression criteria, 98 genes were upregulated and 267 were downregulated under HL, whereas 189 were upregulated and 164 were downregulated under BL.

Although the experiments were conducted under strictly anoxic conditions, several genes annotated as antioxidant and redox-related proteins exhibited higher expression in BL cultures. These included genes encoding superoxide dismutase (MA_RS08180), peroxiredoxin (MA_RS03240) and cytochrome-c peroxidase (MA_RS15315). Likewise, higher expression was observed for a thioredoxin domain-containing protein (MA_RS19415), a thioredoxin family protein (MA_RS20570) and a protein containing a ferredoxin–thioredoxin reductase catalytic domain (MA_RS08600). Four additional genes annotated as flavodoxin family or flavodoxin domain-containing proteins also exhibited higher expression.

In contrast, genes encoding eight subunits of the F_420_H_2_ dehydrogenase (Fpo) complex showed lower expression under BL. These included fpoD, fpoH, fpoI, fpoJ, fpoK, fpoL, fpoM and fpoN, with log₂FC values ranging from −3.09 to −2.08. The largest decreases within this group corresponded to fpoM (MA_RS07810) and fpoL (MA_RS07805). Conversely, higher expression was observed for mtaC (MA_RS08400), encoding a methanol-corrinoid protein, and fhcD (MA_RS00045), encoding formylmethanofuran-tetrahydromethanopterin N-formyltransferase.

Furthermore, differences were observed in genes annotated in transcriptional regulation and other cellular functions. A MerR family transcriptional regulator (MA_RS05165) exhibited higher expression, together with three genes encoding CBS domain-containing proteins, MA_RS24250, MA_RS24255 and MA_RS24260. The largest positive expression change corresponded to an IS481-like element ISMac4 family transposase (MA_RS07155), whereas the largest negative change corresponded to a hypothetical protein (MA_RS25085). Finally, 84 genes were annotated as hypothetical proteins, of which 36 exhibited higher expression and 48 showed lower expression in BL treatments relative to DC.

### Light-induced growth arrest is reversible after transfer to darkness

In the SL and BL cultures maintained under continuous illumination, the lighting system was switched off after 276 hours of incubation, as no growth or gas production was detected. The cultures derived from these experiments were used to determine whether the cells possess the ability to reverse light-induced stress. Following a long lag phase, these cultures exhibited growth comparable to that of the control cultures kept in darkness (DC) (Figure 3A). Furthermore, these cells produced significant quantities of CH_4_ and CO_2_. BL cultures exhibited a shorter lag phase compared to SL cultures. Although total CH_4_ production is lower, it is comparable to that of BL cultures under photoperiod. The SL cultures showed complete recovery upon being transferred to darkness.

### Pre-exposure to near-infrared light shortens the lag phase under subsequent blue light

The effect of pre-acclimation to different wavelengths was evaluated during a second exposure to blue light in new cultures (a new generation of cells). Cultures pre-exposed to near-infrared (NIR) light showed a statistically significant reduction in the lag phase compared to the other treatments (Figure 3D); however, this pre-exposure did not alter maximum growth or doubling time. All cultures previously exposed to light produced more methane compared to DC (Table S4). No statistically significant differences in final CO_2_ production were observed among the different treatments. Following a second exposure to blue light, the production rates of CH_4_ and CO_2_ in cultures pre-adapted to BL were significantly higher than in those containing cells derived from cultures grown under dark (DC) or red light (RL) conditions.

### Exposure to light does not alter the absorbance of cofactor F_420_ in cell extracts

Finally, we hypothesized that cofactor F_420_ could function as an endogenous chromophore by directly absorbing light near the blue region of the visible spectrum. To test this hypothesis, we examined the effects of BL and IR light on the UV-Vis spectra of anaerobic cytosol-enriched cell extracts using two complementary approaches. First, cell extracts obtained from dark-incubated cultures were directly exposed to BL or IR light following extraction (post-extraction illumination; Figure 5A). Second, UV-Vis spectra were analyzed from cell extracts prepared from cultures grown under different illumination conditions (Figure 5B). While no statistically significant differences in absorbance around 420 nm were observed compared with the dark control (DC), BL-exposed cultures displayed a tendency toward reduced absorbance at this wavelength.

**Figure 5.**
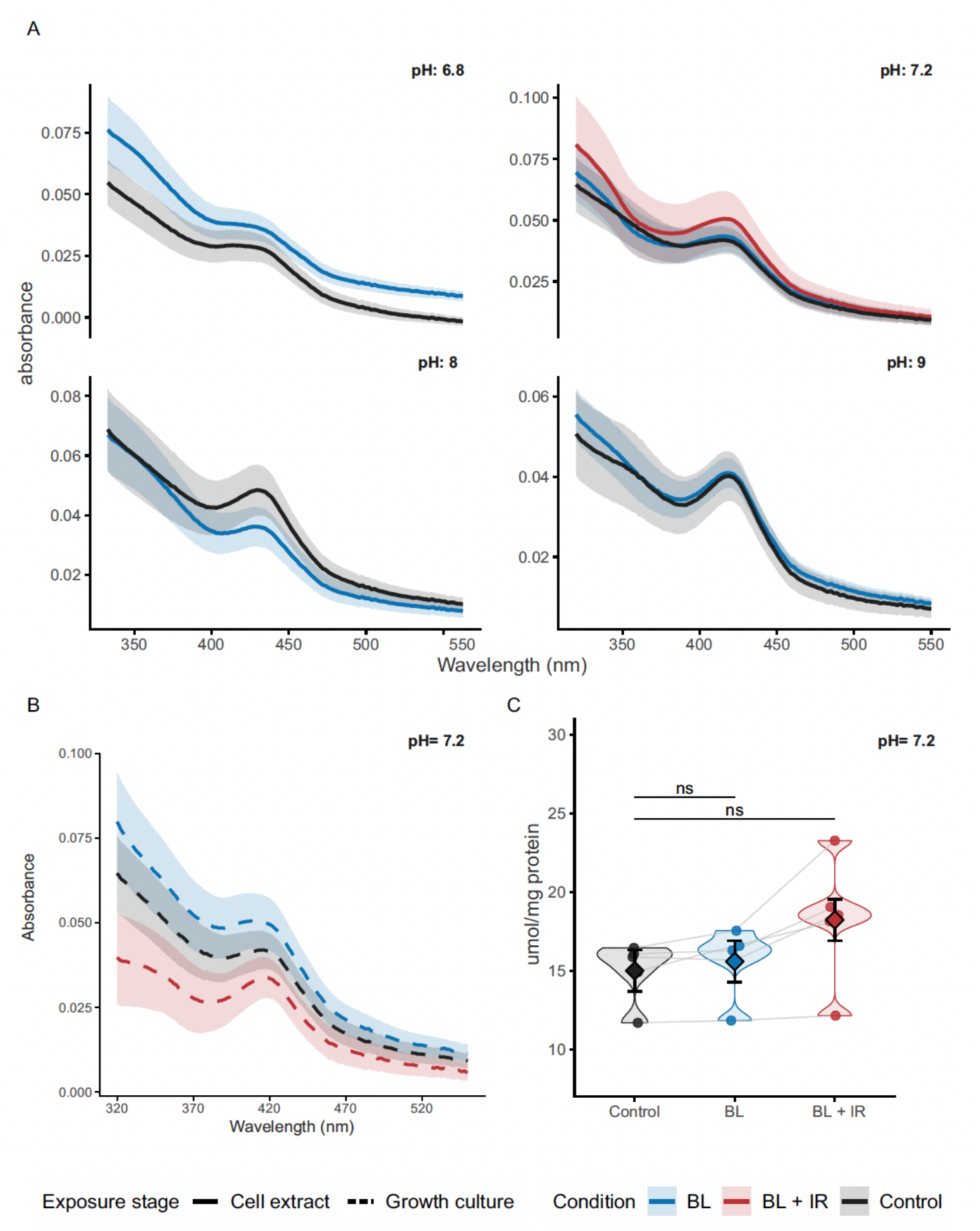
The UV-Vis spectra of the cytosolic fractions subjected to post-extraction light treatments. Panel A: UV–Vis spectra of cell extracts prepared from control cultures harvested during exponential phase. After extraction, samples were maintained without illumination (black), exposed to blue light (BL; 460 nm; blue), or exposed sequentially to blue light followed by infrared light (BL → IR; 460 nm followed by 850 nm; red, where shown). All treatments were performed under anoxic conditions. Spectra are presented at pH 6.8, 7.2, 8.0, and 9.0. Panel B presents UV-Vis spectra of cytosolic fractions obtained from exponential-phase cultures grown at pH 7.2 under different light conditions. The cultures grown under IR are displayed in red lines. Dashed lines indicate the distinction between exposure during cellular growth and post-extraction illumination. In this experiment, the cytosolic fractions were not exposed to light after extraction. All lines represent the mean spectrum, and shaded regions indicate the mean ± standard deviation across five paired biological replicates. Control extracts are shown in black, while extracts exposed to blue light (BL; 460 nm) are shown in blue. Panel C presents violin distributions, accompanied by all pertinent biological observations. The diamonds represent the model-estimated means, while the bars illustrate the 95% confidence intervals. The F_420_ concentration was calculated from the corrected absorbance at 420 using ε420 = 41,400 M^−1^ cm^−1^, with a 1-cm path length. The models incorporated biological replicates as a blocking factor. The Holm correction was applied to bands within the extract-exposure experiment.

**Figure 6.**
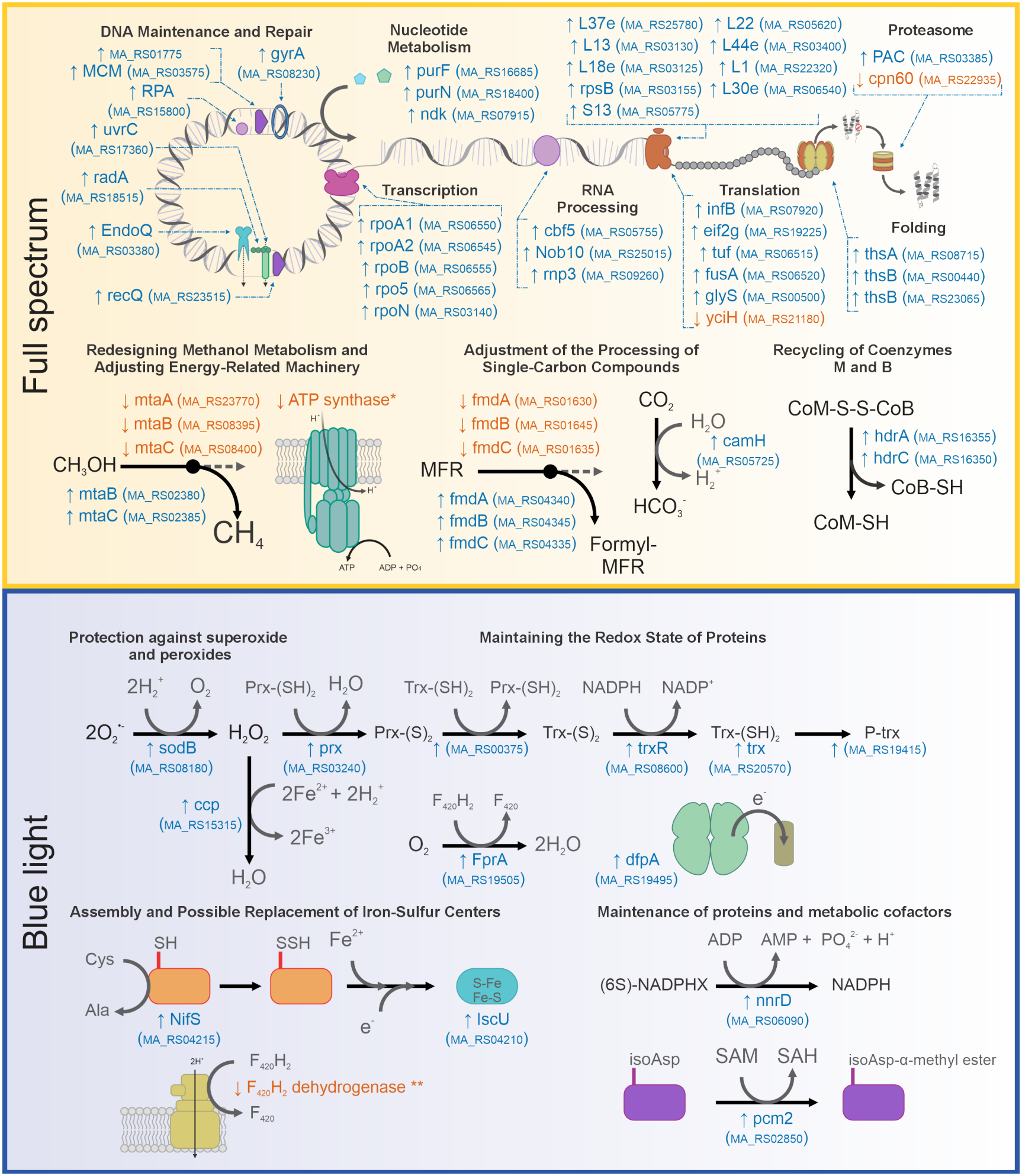
Conceptual model of the transcriptional responses of *Methanosarcina acetivorans* to exposure to full-spectrum visible light and blue light. Model based on gene expression relative to dark controls. Cultures full-spectrum high light (HL; 8.2 mol quanta m^-2^ day^-1^) or blue light (BL; 1.3 mol quanta m^-2^ day^-1^) under a 12 h light/12 h dark photoperiod at 28 °C, with 100 mM methanol, and harvested during early stationary phase. Arrow orientation denotes the direction of expression change: ↑, higher expression; ↓, lower expression relative to the corresponding dark control. All genes included meet the selection criteria of adjusted *p* < 0.05 and |log_2_ fold change| ≥ 1. Functional connections represent proposed relationships rather than demonstrated changes in metabolic activity or causal mechanisms. * ATP synthase-related genes with lower expression under HL: MA_RS21665 (ahaH, subunit H), MA_RS21670 (subunit I), MA_RS21680 (subunit E), MA_RS21685 (subunit C), MA_RS21690 (subunit F), MA_RS21695 (subunit A), MA_RS21700 (subunit B), and MA_RS12675 (aha, annotated subunit β). ** Fpo subunit genes with lower expression under BL: MA_RS07810 (fpoM), MA_RS07780 (fpoH), MA_RS07805 (fpoL), MA_RS07815 (fpoN), MA_RS07800 (fpoK), MA_RS07775 (fpoD), MA_RS07785 (fpoI), and MA_RS29335 (fpoJ).

## DISCUSSION

### Visible light induces cellular stress and shapes microbial capabilities

Visible light inhibits the growth and methylotrophic methanogenesis of the model methanogen *Methanosarcina acetivorans*. The light treatments used in this study represent a gradient of environmentally relevant exposures that methanogens may encounter in natural habitats (*3*, *20–22*), suggesting that light availability could be an important, though underappreciated, factor influencing methanogenesis in multiple ecosystems.

Previous studies have shown that the growth of multiple species of methanogenic archaea, including *M. acetivorans*, is particularly sensitive to wavelengths between 370 and 430 nm (*2*). Our results extend these observations by showing that the magnitude of inhibition is influenced not only by wavelength, but also by initial cell density, daily photon dose, and the temporal distribution of light exposure. Cell cultures exposed to higher photon doses exhibited stronger growth inhibition, whereas increasing the initial biomass reduced sensitivity to visible light. In addition, cultures exposed to a 12 h light/12 h dark photoperiod (simulating the day and night) were generally less affected than those exposed to continuous illumination, indicating that periods of darkness partially mitigate the inhibitory effects of light. These findings suggest that the physiological response of *M. acetivorans* to visible light depends on both the intensity and duration of light exposure, as well as the capabilities of cells to respond to or recover from light-induced stress.

Visible light is an environmental factor that influences nutrient cycling in microbial mats and shallow coastal sediments, where methanogens coexist with photosynthetic microorganisms and anaerobic bacteria (*20*). While light intensity can decrease by up to 80% in the first 2 mm of depth of microbial mats (*23*), methanogens are exposed to daily light-dark cycles. Our results suggest that visible light can influence methane and carbon dioxide production rates during hydrogen-independent methylotrophic methanogenesis by suppressing growth of methanogens and their metabolism during periods of illumination. Consequently, methanogenesis may proceed more rapidly during darkness, leading to higher methane and carbon dioxide production rates at night than during the day.

The enhanced accumulation of CH_4_ and CO_2_ observed under continuous low-light exposure indicates that illumination does not have a universally inhibitory effect on *M. acetivorans*. Rather, low photon doses may exert a stimulatory effect on methanogenesis, consistent with previous reports showing increased methane production during anaerobic digestion (*3*). The mechanisms underlying this response are still unclear, but our results suggest that methanogens may respond differently to low and high light intensities, or that visible light may directly affect the electron transfer during methanogenesis.

Active methanogenesis has also been reported in the oxygenated water column of lakes, suggesting that methanogens can remain metabolically active in illuminated environments and may interact closely with photoautotrophic microorganisms (*21*, *24*). These observations raise the possibility that light-dependent processes influence the metabolism of methanogens, either directly, through cellular responses to light exposure, or indirectly, through metabolic interactions with phototrophic organisms. Consequently, associations between methanogens and photoautotrophs could help establish previously unknown links between photosynthesis and the methane cycle in aquatic ecosystems.

In addition, periods of darkness may allow cells to repair damage induced by light exposure. Consistent with this possibility, we observed in BL the upregulation of genes involved in antioxidant defense, redox homeostasis. And in HL upregulation of genes involved in energy metabolism, and DNA repair. Similar responses have been reported in photosynthetic bacteria following photodamage, where dark periods facilitate recovery by activating cellular repair and stress-response pathways (*20*, *25*).

Lower expression of the CobW family protein (MA_RS22945) and the TCP1/Cpn60 family protein (MA_RS22935) links the high-light response to previous findings in the *Δmc1b* mutant, where these same genes were downregulated (*26*). Because both genes are located near methyltransferase genes involved in methylotrophic methanogenesis, part of the high-light response may overlap with chromatin-associated regulation. Likewise, reduced expression of *cheA*, *cheR*, and *cheB* could suggest alterations in environmental sensing and signal transduction, as homologous chemotaxis-associated proteins participate in light responses in *Halobacterium salinarum* (*27*). However, these observations do not establish a role for chemotaxis-related systems in light sensing or phototaxis in *M. acetivorans*, although they provide a basis for future research on signaling mechanisms in methanogenic archaea.

### Blue light selectively inhibits methanogenesis

Wavelength-dependent experiments show that continuous exposure to BL (460 nm) completely prevented detectable growth and gas production. In contrast, cultures exposed to RL (630 nm) or NIR (860 nm) exhibited growth and gas production patterns higher than DC. Our findings identify blue light as the main inhibitory region of the spectrum and suggest that illumination with specific wavelengths may provide a means to selectively control methanogen growth and methanogenesis rates. Although the practical application of this approach remains to be explored, selective exposure to blue light could be used to modulate methane production in engineered systems where light management is feasible.

Given that the genes encoding chromophores or photoreceptors, such has the Kai proteins (*25*) have not been identified in the genome of *M. acetivorans*, cofactor F_420_ could potentially function as an endogenous chromophore by directly absorbing blue wavelengths of visible light and serving as a signal for light detection (*28*) Deazaflavin F_O_ (8-HDF), the chromophore precursor of coenzyme F_420_, functions as a light-harvesting antenna in the class II CPD photolyase of *Methanosarcina mazei* (*57*). This finding provides direct evidence that deazaflavins can absorb blue light and support light-dependent catalysis in *Methanosarcina* species. However, our UV-vis spectra analyses showed no statistically significant changes in absorbance near 420 nm or in protonation state under the conditions tested. While these results do not support substantial light-induced alterations in the absorbance properties of the cofactor F_420_, we cannot rule out potential modifications in its abundance, redox state, or interactions with cofactor F_420_-dependent enzymes. These ideas are partially supported by our results of differential gene transcription. The use of an external F_420_-containing filter partially alleviated growth inhibition, although growth was not restored to the level observed in dark-incubated cell cultures. Furthermore, reduced forms of F_420_ cannot oxidize in the presence of oxygen unless cell extracts are present (*29*). Likewise, the preservation of the characteristic F_420_ spectra in our cell extracts does not exclude a role for this cofactor in transient photochemical reactions. Further studies are needed to determine how the F_420_ cofactor or derived molecules are involved in the detection of blue light or in cellular responses following blue light exposure.

Eight genes encoding Fpo subunits were downregulated in BL light-exposed cells relative to the dark control. Given the central role of Fpo in coupling F_420_H_2_ oxidation to energy conservation during methanogenesis (*30*, *31*), this coordinated response suggests that light exposure alters the regulation of F_420_-dependent electron transport. Therefore, reduced *fpo* expression may indicate adjustments in energy metabolism and redox homeostasis that accompany the physiological response to light.

Blue light exposure may also affect one-carbon metabolism during methylotrophic methanogenesis, specifically affecting the corrinoid-dependent methanol methyltransferase system. In *M. acetivorans*, MtaB, the corrinoid-containing protein MtaC, and MtaA mediate transfer of the methanol-derived methyl group to coenzyme M (*32*). In *M. barkeri*, an activation protein influences the delay preceding methyl transfer without substantially changing the maximum reaction velocity (*33*). This could explain why blue light exposure alters the expression of corrinoid-containing proteins. In our experiments, the methanol methyltransferase genes showed contrasting responses depending on the type and intensity of light, suggesting selective regulation of alternative methyltransferase systems (*34*).

Another potential target of blue light is methyl-coenzyme M reductase (Mcr), the key enzyme responsible for methane formation during methanogenesis. This possibility is supported by the observed transcriptional response of methanogenesis-related genes and the presence of the highly specialized, nickel-containing tetrapyrrolic cofactor F_430_ within the active site of Mcr. Illumination above 400 nm partially activated inactive Mcr from *Methanobacterium*, restoring methane-forming activity that persisted after light exposure (*58*). This photoactivation may involve reductive conversion of the cofactor F_430_ nickel center to its catalytically active Ni(I) state, although direct absorption of light by cofactor F_430_ was not demonstrated yet. ATP-dependent activation of Mcr has been also demonstrated in *Methanococcus maripaludis*, showing that its activity can be restored by enzyme reactivation (*35*). These findings suggest that illumination can influence Mcr activity and raise the possibility that light-dependent alterations in the activation or redox state of Mcr contribute to the inhibition of methanogenesis observed in *M. acetivorans*; however, they do not demonstrate that Mcr is the direct target of the light-induced inhibition.

Although *M. acetivorans* lacks hydrogenases, its metabolism relies on numerous iron-dependent enzymes, including iron-sulfur proteins involved in electron transfer and energy conservation. Previous demonstrations of UV-A/blue-light inactivation of the iron-containing hydrogenase Hmd in other methanogens (*59*) suggest that metalloproteins can be susceptible to photochemical damage. Together with the differential expression of genes associated with iron-sulfur cluster repair observed in our study, these findings suggest that blue light may perturb iron-dependent metabolic processes in *M. acetivorans*, a hypothesis that requires further biochemical validation.

Finally, the differential expression of genes encoding antioxidant and redox-active proteins, particularly superoxide dismutase, peroxiredoxin and thioredoxin-related systems (*36*, *37*) suggests that the inhibitory effects of blue light may be mediated by redox-dependent processes. These enzymes have also been associated with pre-acclimation to oxygen in *M. acetivorans* (*37*), in which constant exposure to low amounts of oxygen allows for greater tolerance. However, further studies are needed to determine the molecular mechanisms linking blue light exposure to alterations in redox homeostasis and physiology of methanogens.

Based on differential gene expression relative to controls incubated in the dark, we propose a conceptual model in which full-spectrum light and blue light trigger distinct cellular responses in *M. acetivorans* (**Figure 5B**). Full-spectrum light primarily influences electron transfer processes associated with methylotrophic methanogenesis and cellular repair, whereas blue light preferentially modulates pathways related to redox stress and the maintenance of iron-sulfur clusters. Overall, these responses may contribute to the reduction in growth and methylotrophic methanogenesis observed under light exposure. These observations support a model in which different regions of the visible spectrum modulate the physiology of methanogens through partially distinct mechanisms, leading to differential effects on energy metabolism, redox homeostasis, and cellular stress responses.

#### Pre-exposure to near-infrared light shortens the lag under blue light

Prior exposure to near-infrared (IR) light modified the subsequent response of *M. acetivorans* to blue light, primarily by shortening the lag phase. The absence of a corresponding reduction in doubling time suggests that pre-exposure with IR light facilitated the transition to active growth rather than increasing the proliferation rate during exponential growth. These cultures also produced more methane despite exhibiting lower methane production rates. These findings suggest that photo-acclimation may partially mitigate the toxic effects of blue light and promote recovery from light-induced stress.

Experimental evidence in *M. acetivorans* supports the relationship between methanogenesis and transcriptional regulation. Deletion of HdrED altered the expression of methanol methyltransferase genes, including mtaC2, mtaB3, and mtaC3, as well as genes involved in coenzyme B biosynthesis and one-carbon metabolism (*38*). These findings show that perturbations in energy-conserving pathways can trigger coordinated changes in methylotrophic methanogenesis. Consequently, prior exposure to light may alter the metabolic state in which cells interact with blue light, thereby influencing their subsequent response.

A broader precedent for light-induced physiological preparation comes from non-photosynthetic bacteria. It has been reported that prior exposure to red or far-red light enhances tolerance to subsequent water limitation through bacteriophytochrome-dependent regulation (*39*). These findings suggest that light can function as environmental cue, preparing cells for future stress rather than acting solely as an immediate stressor. Similarly, our results suggest that prior IR exposure induces a preconditioned physiological state that reduces the inhibitory effects of blue light, potentially through alterations in methanogenesis and redox homeostasis.

In conclusion, our findings highlight light availability as a previously underestimated factor influencing the growth of methanogens and rates of methylotrophic methanogenesis, with potential consequences for the temporal and spatial regulation of carbon and energy fluxes in diverse ecosystems.

## MATERIALS AND METHODS

### Microbial strain, cultivation conditions and growth monitoring

The methanogen *Methanosarcina acetivorans* strain C2A (DSM 2834) was obtained from the Deutsche Sammlung von Mikroorganismen und Zellkulturen (DSMZ) and used throughout this study.

High-salt medium was prepared in an anaerobic chamber (COY Instruments, USA) as reported in (*40*) and supplemented with 100 mM of methanol as the sole carbon source. The medium was buffered with 35 mM HEPES instead of sodium bicarbonate, with initial pH of 6.8. Sodium sulfide (1.04 mM) and cysteine (8.2 mM) were used as reducing agents to establish anoxic conditions. Vitamin and trace mineral solutions were each added at 1% (v/v). Cultures were grown in 118 mL serum bottles containing 50 mL of medium, with an N_2_/H_2_ headspace (97.5:2.5, v/v) at atmospheric pressure. Gas mixtures (Certified Standard Specification) were supplied by Airgas (Radnor, PA, USA). Cultures were incubated under strictly anaerobic conditions at 28 °C without shaking. Growth was monitored by measuring optical density at 600 nm (OD_600_) a UV-spectrophotometer (model UV-1600PC, VWR International, Radnor, PA, EE. UU.). Methane (CH_4_), hydrogen (H_2_), and carbon dioxide (CO_2_) were quantified by gas chromatography (Shimadzu, Kyoto, Japan) to assess microbial metabolic activity. To minimize disturbance to the anaerobic cultures, measurements were performed in the same order at each sampling time point. Headspace gas samples (1000 µL) were collected first, followed by headspace pressure measurements using a digital manometer. Finally, liquid samples (1 mL) were collected for OD_600_ determination.

### PAR LED Light system

We used an experimental lighting system consisting of custom-built LED lamps and control software. This system was developed in (*22*). Each lamp incorporates a 100 W BC Series High CRI COB-LED-400L-100W unit (YujiLEDS®), selected for its broad spectral coverage within the photosynthetically active radiation range (PAR, 400–700 nm). This illumination is hereafter referred to as full-spectrum light. The LEDs were operated without pulsed modulation to provide stable illumination. Depending on the experiment, cultures were exposed to a 12 h light/12 h dark photoperiod or continuous illumination. Under the photoperiod exposition, light intensity followed a sinusoidal profile, with peak photon flux densities of 50, 300, and 700 µmol quanta m^-2^ s^-1^ and corresponding measured daily light integrals (DLIs) of 1.3, 8.2, and 19.1 mol quanta m^-2^ day^-1^, respectively (Figure S1). Under continuous illumination, the same DLIs were delivered uniformly over 24 h at constant photon flux densities (same daily photon dose) of approximately 15.0, 94.9, and 221.1 µmol quanta m^-2^ s^-1^, respectively (Figure S2). The light exposition used in each experiment is specified in the corresponding section.

Daily light integral (DLI, mol quanta m^-2^ day^-1^) was calculated by integrating the measured photon flux density (µmol quanta m^-2^ day^-1^) over each 24 h period (Figure S2). For sinusoidal light cycles, this calculation accounted for changes in photon flux density throughout the light period. Under continuous illumination, DLI was calculated by multiplying the constant photon flux density by 86,400 s and converting micromoles to moles.

In all experiments, light entered the culture bottles through their bases. Light levels were calibrated at the position occupied by the liquid phase, accounting for light attenuation through the bottle base. For full-spectrum experiments, photon flux density was measured using a quantum sensor connected to a LI-1400 data logger (LI-COR, USA).

For the experiments of blue light (BL; 460 nm), red light (RL; 630 nm), or infrared light (IR; 850 nm) we use a colour leds (Waveform Lighting, USA). The BL and RL experiments were conducted under either a 12-hour light/12-hour dark photoperiod or continuous illumination, with a DLI of 1.3 mol quanta m^-2^ day^-1^ in both protocols of exposition (same daily photon dose). Under the photoperiod exposition, light intensity followed a sinusoidal profile with a peak photon flux density of 50 µmol quanta m^-2^ day^-1^, (Figure S2). Under continuous illumination, photon flux density was maintained at approximately 15.0 µmol quanta m^-2^ day^-1^. BL and RL photon flux densities were measured using an SQ-500-SS quantum sensor (Apogee, USA). For calibration, a bottle identical to those used for cultivation was cut to allow placement of the sensor against the inner surface of its base, so that measurements accounted for light transmission through the bottle material.

IR experiments were conducted under a 12 h light/12 h dark photoperiod using a sinusoidal control signal, with the maximum lamp operating voltage (12 V) applied at the peak of the cycle. IR irradiance was not quantified because the emission wavelength was outside the measurement range of the quantum sensor; therefore, no DLI was determined for this treatment.

The intensity of light treatments was determined as follows: 1.3, 8.2, and 19.1 mol quanta m^-2^ day^-1^ were designated as low light (LL), high light (HL), and super light (SL), respectively. The absence of light (control) was designated as the dark condition (DC).

### Growth assays of *Methanosarcina acetivorans* in light conditions

To determine the optimal initial optical density (OD_600_I), we used a two-factor factorial design (3 × 3) to evaluate the effects of initial cell density and light treatment on growth and gas production kinetics. Cultures were inoculated at OD_600_I values of 0.025, 0.05, or 0.1 and maintained in darkness (DC) or exposed to LL or HL treatments. Light treatments were applied under a 12 h light/12 h dark photoperiod for 180– 276 h using the sinusoidal profiles described above. Each experimental combination included three independent biological replicates, yielding 27 experimental units. The response variables evaluated were doubling time, lag time, and the maximum production rates of CH_4_ and CO_2_.

The selected initial OD_600_ of 0.025 was used in subsequent experiments. A two-factor factorial design (2 × 4) was used to evaluate the effects of protocol exposition and light treatment on growth kinetics and gas production. Cultures were maintained under either a 12 h light/12 h dark photoperiod or continuous illumination. Each protocol of exposition included a dark control and three full-spectrum light treatments (LL, HL, and SL). DC were maintained without illumination throughout cultivation. Each experimental combination included three independent biological replicates, yielding 24 experimental units. The response variables evaluated were doubling time, lag time, and total CH_4_ and CO_2_ production at 276 h of cultivation.

Responses to different light wavelengths and protocol of exposition were subsequently evaluated in two independent experiments, each using a one-factor design. The BL experiments included three conditions: a DC, a 12 h light/12 h dark photoperiod, and continuous illumination. The RL experiments included the same three conditions, together with an IR treatment applied under a 12 h light/12 h dark photoperiod. BL and RL treatments received an intensity of 1.3 mol quanta m⁻² day⁻¹ under both protocol exposition, as described above. Each condition included three independent biological replicates, yielding nine and twelve experimental units, respectively. The response variables evaluated were doubling time, lag time, maximum OD_600_, total CH_4_ and CO_2_ production, and the maximum production rate of each gas.

For all experiments, growth and gas production curves were fitted separately for each biological replicate using the Baranyi–Roberts model for OD_600_ (*41*, *42*) and the logistic model (*43*) for CH_4_ and CO_2_ production.

### Preparation of anaerobic cytosol-enriched cell extracts and UV-Vis spectroscopy

Ten independent cultures grown under the optimal conditions described above were harvested during the exponential phase by centrifugation at 5,000 x g for 15 min at 4 °C. Cell pellets were resuspended in a buffer containing 20 mM Tris and 1 mM EGTA (pH 7.2) and lysed (*44*). Lysates were clarified by centrifugation at 16,000 × g for 15 min at 4 °C, and the supernatants were collected for spectral analysis. Each biological replicate was processed separately under anoxic conditions in an anaerobic chamber.

Extracts from five cultures served as controls, whereas extracts from the remaining five cultures were exposed to blue light (460 nm) and subsequently to infrared light (850 nm). Light intensities and exposure durations were 204 µmol quanta m^-2^ s^-1^ for 15 minutes. For measurements at different pH values, extract aliquots containing 150 µg of protein (approximately 50 µL) were added to 700 µL of buffer containing 20 mM Tris and 1 mM EGTA, prepared at pH 6.8, 7.2, 8.0, or 9.0. Samples were prepared in the anaerobic chamber and transferred to sealed cuvettes to maintain anoxic conditions during measurements outside the chamber. UV-Vis spectra were recorded from 250 to 700 nm using a multi-cell spectrophotometer (Agilent, Santa Clara, CA, USA).

In a separate experiment, cell extracts were prepared from cultures maintained in darkness or exposed to BL or IR until the early stationary phase. BL cultures received a daily light integral of 1.3 mol quanta m⁻² day⁻¹. Each treatment included five independent biological replicates, which were harvested and processed separately using the extraction procedure described above at pH of 7.2.

### Transcriptomic analysis

Two RNA-seq experiments involving *M acetivorans* were analyzed, with four independent biological cultures per group harvested during the early stationary phase. The first comprised 12 rRNA-depleted libraries: a control without BL at 28 °C, photoperiod BL at 28 °C, and continuous BL at 28 °C, with methanol as the carbon source. The second comprised eight total RNA libraries from control and HL in photoperiod cultures, both maintained at 28 °C. The experiments were processed and analyzed separately.

Paired-end reads were processed using nf-core/rnaseq 3.27.0 (*45*, *46*) and Nextflow 25.10.7 (*47*), adapters and low-quality bases were trimmed using Trim Galore 2.3.0 (*48*). The *M. acetivorans* C2A reference genome, assembly GCF_000007345.1_ASM734v1, and its associated annotation were used. Transcript sequences were generated using GffRead 0.12.7 (*49*), reads were aligned against these sequences using Bowtie2 2.5.4 (*50*), and abundances were estimated using Salmon 2.7.0 (*51*).

Quantifications were imported into R 4.6.2 using tximport 1.40.0 (*52*), retaining estimated counts and effective lengths for analysis with DESeq2 1.52.0 (*53*). The primary analysis was restricted to protein-coding genes with ≥10 estimated counts in at least four samples within each experiment. Normalization was estimated using this gene set; TPM values were not used for statistical testing.

Variation among biological replicates was examined using variance-stabilizing transformation, principal component analysis of the 500 most variable genes, Pearson correlations, and Euclidean distances. Differential expression was assessed using negative binomial generalized linear models and Wald tests in DESeq2, with the design ‘∼ group’.

The *p* values were adjusted using the Benjamini–Hochberg procedure separately for each contrast (*54*). Genes were selected using an adjusted *p* value <0.05 and an absolute log₂ fold change ≥1, with the effect-size threshold applied as a post hoc filter. Volcano plots were generated using ggplot 2 4.0.3 (*55*) and ggrepel 0.9.8 (*56*).

### Statistical analysis

Each response variable was analyzed separately using one estimate per independent biological replicate. Descriptive results are presented as mean ± standard deviation (n = 3 per experimental condition).

Two-way ANOVA was used for both factorial experiments. The initial-density experiment evaluated the effects of initial OD_600_, light treatment, and their interaction, whereas the protocol of exposition experiment evaluated the effects of exposure regime, light treatment, and their interaction. Models were fitted by ordinary least squares, using Type III partial F-tests with sum-to-zero contrasts. Effect sizes were expressed as partial eta squared (η²p). Post hoc simple-effect comparisons contrasted light treatments within each initial OD_600_ level in the first experiment, and light treatments within each protocol of exposition and protocol of exposition within each light treatment in the second experiment. P-values were adjusted using Holm’s procedure within each comparison family.

The BL, RL- and IR experiments were analyzed independently, with experimental condition treated as a single factor with three or four levels, respectively. Differences among conditions were evaluated using one-way ANOVA followed by Tukey’s honestly significant difference test. No direct statistical comparisons were made between these independent experiments.

Residual normality was assessed using the Shapiro–Wilk test and Q–Q plots. Homogeneity of variance was evaluated using the Brown–Forsythe test and the ratio of the largest to the smallest group variance. Studentized residuals and Cook’s distance were examined to identify potentially outlying or influential observations.

The *p*-values from omnibus tests were adjusted using the Benjamini–Hochberg procedure to control the false discovery rate. Adjustment families were defined separately for each experiment, biological variable (OD_600_, CH_4_, or CO_2_), and response-variable class (primary or secondary); for factorial analyses, families were further separated by model term. Statistical significance was assessed at α = 0.05. Where shown, letters summarize adjusted post hoc comparisons and are interpreted only within the same experiment and response variable and, for factorial experiments, within the corresponding initial OD_600_ level or protocol of exposition.

All statistical analyses were performed in R version 4.6.1 using the RStudio integrated development environment.

## Funding

This work did not receive external funding.

## Acknowledgments

This work was supported by start-up funds awarded to MGS-M by the University of Connecticut (UConn). The authors thank Steven Kilmetz and Brooke Kvedar, members of the UConn Microbial Ecophysiology Laboratory, for their assistance in preparing samples for RNA sequencing and in conducting pilot experiments. We thank the founders, organizers, and members of the Archaea Power Hour and Archaea.Bio initiatives for creating a vibrant global community that highlights archaeal research and fosters the open exchange of protocols, tools, and ideas.

## Author contributions

- Conceptualization: MGS-M
- Methodology: CIO-O, MGS-M, MIM-R, KG-C
- Investigation: CIO-O, MGS-M
- Visualization: CIO-O
- Funding acquisition: MGS-M
- Project administration: CIO-O, MGS-M
- Supervision: MIM-R, KG-C, CIO-O, MGS-M
- Writing – original draft: CIO-O, MGS-M
- Writing – review & editing: MIM-R, KG-C, CIO-O, MGS-M

## Competing interests

The authors declare no competing financial interests.

## Statement on the use of artificial intelligence (AI) tools

Claude (Anthropic) and ChatGPT (OpenAI) were used to assist with coding and data querying. All AI-assisted code, analyses, and outputs were critically reviewed and validated by the authors, who take full responsibility for the accuracy and integrity of the manuscript.

## Supplementary Material

Additional results are shown in Table S1-S4, and Figure S1-S3. Supplementary files will be deposited in a publicly accessible GitHub repository once this manuscript has been published following a peer-review process.

## Notes

### Competing Interest Statement

The authors have declared no competing interest.

## REFERENCES

1. M. A. Mussi, J. A. Gaddy, M. Cabruja, B. A. Arivett, A. M. Viale, R. Rasia, L. A. Actis, The Opportunistic Human Pathogen Acinetobacter baumannii Senses and Responds to Light. J. Bacteriol. 192, 6336–6345 (2010).

2. K. D. Olson, C. W. McMahon, R. S. Wolfe, Light sensitivity of methanogenic archaebacteria. Appl. Environ. Microbiol. 57, 2683–2686 (1991).

3. C. Tada, K. Tsukahara, S. Sawayama, Illumination enhances methane production from thermophilic anaerobic digestion. Appl. Microbiol. Biotechnol. 71, 363–368 (2006).

4. D. R. Lovley, M. J. Klug, Methanogenesis from Methanol and Methylamines and Acetogenesis from Hydrogen and Carbon Dioxide in the Sediments of a Eutrophic Lake. Appl. Environ. Microbiol. 45, 1310– 1315 (1983).

5. T. D. Mand, W. W. Metcalf, Energy Conservation and Hydrogenase Function in Methanogenic Archaea, in Particular the Genus Methanosarcina. Microbiol. Mol. Biol. Rev. 83, 10.1128/mmbr.00020-19 (2019).

6. R. K. Thauer, Energy metabolism of methanogenic bacteria. Biochim. Biophys. Acta BBA - Bioenerg. 1018, 256–259 (1990).

7. R. K. Thauer, A.-K. Kaster, H. Seedorf, W. Buckel, R. Hedderich, Methanogenic archaea: ecologically relevant differences in energy conservation. Nat. Rev. Microbiol. 6, 579–591 (2008).

8. M. Saunois, A. Martinez, B. Poulter, Z. Zhang, P. A. Raymond, P. Regnier, J. G. Canadell, R. B. Jackson, P. K. Patra, P. Bousquet, P. Ciais, E. J. Dlugokencky, X. Lan, G. H. Allen, D. Bastviken, D. J. Beerling, D. A. Belikov, D. R. Blake, S. Castaldi, M. Crippa, B. R. Deemer, F. Dennison, G. Etiope, N. Gedney, L. Höglund-Isaksson, M. A. Holgerson, P. O. Hopcroft, G. Hugelius, A. Ito, A. K. Jain, R. Janardanan, M. S. Johnson, T. Kleinen, P. B. Krummel, R. Lauerwald, T. Li, X. Liu, K. C. McDonald, J. R. Melton, J. Mühle, J. Müller, F. Murguia-Flores, Y. Niwa, S. Noce, S. Pan, R. J. Parker, C. Peng, M. Ramonet, W. J. Riley, G. Rocher-Ros, J. A. Rosentreter, M. Sasakawa, A. Segers, S. J. Smith, E. H. Stanley, J. Thanwerdas, H. Tian, A. Tsuruta, F. N. Tubiello, T. S. Weber, G. R. van der Werf, D. E. J. Worthy, Y. Xi, Y. Yoshida, W. Zhang, B. Zheng, Q. Zhu, Q. Zhu, Q. Zhuang, Global Methane Budget 2000–2020. Earth Syst. Sci. Data 17, 1873–1958 (2025).

9. K. R. Sowers, S. F. Baron, J. G. Ferry, Methanosarcina acetivorans sp. nov., an Acetotrophic Methane-Producing Bacterium Isolated from Marine Sediments. Appl. Environ. Microbiol. 47, 971–978 (1984).

10. J. Q. García-Maldonado, H. Latisnere-Barragán, A. Escobar-Zepeda, S. Cadena, P. J. Ramírez-Arenas, R. Vázquez-Juárez, M. Rojas-Contreras, A. López-Cortés, Revisiting Microbial Diversity in Hypersaline Microbial Mats from Guerrero Negro for a Better Understanding of Methanogenic Archaeal Communities. Microorganisms 11, 812 (2023).

11. D. H. Buckley, L. K. Baumgartner, P. T. Visscher, Vertical distribution of methane metabolism in microbial mats of the Great Sippewissett Salt Marsh. Environ. Microbiol. 10, 967–977 (2008).

12. H. L. Wong, P. T. Visscher, R. A. White III, D.-L. Smith, M. M. Patterson, B. P. Burns, Dynamics of archaea at fine spatial scales in Shark Bay mat microbiomes. Sci. Rep. 7, 46160 (2017).

13. P. Tomko, C. I. Ovando-Ovando, P. Boussagol, M. G. Santiago-Martínez, P. T. Visscher, Methanogens Through Time and Space: Impact on Earth’s Planetary Evolution and Biogeochemistry. Geosciences 16, 144 (2026).

14. B. K. Pierson, V. M. Sands, J. L. Frederick, Spectral Irradiance and Distribution of Pigments in a Highly Layered Marine Microbial Mat. Appl. Environ. Microbiol. 56, 2327–2340 (1990).

15. Y. Zhu, K. J. Purdy, Ö. Eyice, L. Shen, S. F. Harpenslager, G. Yvon-Durocher, A. J. Dumbrell, M. Trimmer, Disproportionate increase in freshwater methane emissions induced by experimental warming. *Nat*. Clim. Change 10, 685–690 (2020).

16. A. K. Sieczko, N. T. Duc, J. Schenk, G. Pajala, D. Rudberg, H. O. Sawakuchi, D. Bastviken, Diel variability of methane emissions from lakes. Proc. Natl. Acad. Sci. U. S. A. 117, 21488–21494 (2020).

17. Y. Zhu, G. An, C. Zhang, G. Chen, Y. Yang, Why do anaerobes like the light stimulation: Enhanced anaerobic digestion at different wavelengths under ammonia stress. Chem. Eng. J. 483, 149266 (2024).

18. H. Naoki, M. Nishiyama, S. Matsumoto, Inhibition of methanogens increases photo-dependent nitrogenase activities in anoxic paddy soil amended with rice straw. FEMS Microbiol. Ecol. 35, 231–238 (2001).

19. A. Bose, G. Kulkarni, W. W. Metcalf, Regulation of putative methyl-sulphide methyltransferases in Methanosarcina acetivorans C2A. Mol. Microbiol. 74, 227–238 (2009).

20. J. Ye, M. Zhuang, M. Hong, D. Zhang, G. Ren, A. Hu, C. Yang, Z. He, S. Zhou, Methanogenesis in the presence of oxygenic photosynthetic bacteria may contribute to global methane cycle. Nat. Commun. 15, 5682 (2024).

21. H.-P. Grossart, K. Frindte, C. Dziallas, W. Eckert, K. W. Tang, Microbial methane production in oxygenated water column of an oligotrophic lake. Proc. Natl. Acad. Sci. 108, 19657–19661 (2011).

22. K. Gomez-Campo, M. I. Martinez-Rugerio, M. Á. G. Reali, R. A. González-Pech, M. G. Santiago-Martínez, K. E. Turnham, T. C. LaJeunesse, I. B. Baums, S. Enríquez, R. Iglesias-Prieto, Maintenance cost of photosynthesis sets key ecological constraints on zooxanthellate corals. bioRxiv [Preprint] (2026). 10.64898/2026.03.18.712438.

23. M. Kühl, C. Lassen, B. B. Jørgensen, “Optical properties of microbial mats: Light measurements with fiber-optic microprobes” in Microbial Mats, L. J. Stal, P. Caumette, Eds. (Springer, Berlin, Heidelberg, 1994), pp. 149–166.

24. M. Bižić, T. Klintzsch, D. Ionescu, M. Y. Hindiyeh, M. Günthel, A. M. Muro-Pastor, W. Eckert, T. Urich, F. Keppler, H.-P. Grossart, Aquatic and terrestrial cyanobacteria produce methane. Sci. Adv. 6, eaax5343 (2020).

25. M. L. Jabbur, B. P. Bratton, C. H. Johnson, Bacteria can anticipate the seasons: Photoperiodism in cyanobacteria. Science 385, 1105–1111 (2024).

26. A. S. Baskevitch, D. D. Nayak, Histones and nucleoid-associated proteins in Methanosarcina acetivorans mediate recovery from stress and stasis. Microbiol. Spectr. 14, e02785–26 (2026).

27. M. Schlesner, A. Miller, S. Streif, W. F. Staudinger, J. Müller, B. Scheffer, F. Siedler, D. Oesterhelt, Identification of Archaea-specific chemotaxis proteins which interact with the flagellar apparatus. BMC Microbiol. 9, 56 (2009).

28. R. Grinter, C. Greening, Cofactor F420: an expanded view of its distribution, biosynthesis and roles in bacteria and archaea. FEMS Microbiol. Rev. 45, fuab021 (2021).

29. L. D. Eirich, G. D. Vogels, R. S. Wolfe, Distribution of coenzyme F420 and properties of its hydrolytic fragments. J. Bacteriol. 140, 20–27 (1979).

30. D. E. Holmes, T. Ueki, H.-Y. Tang, J. Zhou, J. A. Smith, G. Chaput, D. R. Lovley, A Membrane-Bound Cytochrome Enables Methanosarcina acetivorans To Conserve Energy from Extracellular Electron Transfer. mBio 10, 10.1128/mbio.00789-19 (2019).

31. C. Welte, U. Deppenmeier, Bioenergetics and anaerobic respiratory chains of aceticlastic methanogens. Biochim. Biophys. Acta BBA - Bioenerg. 1837, 1130–1147 (2014).

32. M. A. Pritchett, W. W. Metcalf, Genetic, physiological and biochemical characterization of multiple methanol methyltransferase isozymes in Methanosarcina acetivorans C2A. Mol. Microbiol. 56, 1183–1194 (2005).

33. P. J. Daas, K. A. Gerrits, J. T. Keltjens, C. van der Drift, G. D. Vogels, Involvement of an activation protein in the methanol:2-mercaptoethanesulfonic acid methyltransferase reaction in Methanosarcina barkeri. J. Bacteriol. 175, 1278–1283 (1993).

34. A. Bose, M. A. Pritchett, M. Rother, W. W. Metcalf, Differential Regulation of the Three Methanol Methyltransferase Isozymes in Methanosarcina acetivorans C2A. J. Bacteriol. 188, 7274–7283 (2006).

35. F. Ramírez-Amador, S. Paul, A. Kumar, C. Lorent, S. Keller, S. Bohn, T. Nguyen, S. Lometto, D. Vlegels, J. Kahnt, D. Deobald, F. Abendroth, O. Vázquez, G. Hochberg, S. Scheller, S. T. Stripp, J. M. Schuller, Structure of the ATP-driven methyl-coenzyme M reductase activation complex. Nature 642, 814–821 (2025).

36. R. Sheehan, A. C. McCarver, C. E. Isom, E. A. Karr, D. J. Lessner, The Methanosarcina acetivorans thioredoxin system activates DNA binding of the redox-sensitive transcriptional regulator MsvR. J. Ind. Microbiol. Biotechnol. 42, 965–969 (2015).

37. R. Jasso-Chávez, M. G. Santiago-Martínez, E. Lira-Silva, E. Pineda, A. Zepeda-Rodríguez, J. Belmont-Díaz, R. Encalada, E. Saavedra, R. Moreno-Sánchez, Air-Adapted Methanosarcina acetivorans Shows High Methane Production and Develops Resistance against Oxygen Stress. PLoS ONE 10, e0117331 (2015).

38. N. R. Buan, W. W. Metcalf, Transcriptional response of Methanosarcina acetivorans to repression of the energy-conserving methanophenazine: CoM-CoB heterodisulfide reductase enzyme HdrED. Microbiol. Spectr. 12, e00957–24 (2024).

39. B. M. Hatfield, B. LaSarre, M. Liu, H. Dong, D. Nettleton, G. A. Beattie, Light cues induce protective anticipation of environmental water loss in terrestrial bacteria. Proc. Natl. Acad. Sci. 120, e2309632120 (2023).

40. M. G. Santiago-Martínez, J. G. Ferry, “Methods for Culturing Anaerobic Microorganisms” in Oxygen Sensing: Methods and Protocols, E. E. Weinert, Ed. (Springer US, New York, NY, 2023; 10.1007/978-1-0716-3080-8_14), pp. 231–238.

41. J. Baranyi, T. A. Roberts, A dynamic approach to predicting bacterial growth in food. Int. J. Food Microbiol. 23, 277–294 (1994).

42. D. Dey, D. Mukherjee, P. Ghosh, D. Chakravortty, Thirty years of the Baranyi and Roberts model: Predictions, precautions, risk assessment, and beyond. J. Biosci. 50, 65 (2025).

43. A. Tsoularis, J. Wallace, Analysis of logistic growth models. Math. Biosci. 179, 21–55 (2002).

44. M. G. Santiago-Martínez, R. Encalada, E. Lira-Silva, E. Pineda, J. C. Gallardo-Pérez, M. A. Reyes-García, E. Saavedra, R. Moreno-Sánchez, A. Marín-Hernández, R. Jasso-Chávez, The nutritional status of Methanosarcina acetivorans regulates glycogen metabolism and gluconeogenesis and glycolysis fluxes. FEBS J. 283, 1979–1999 (2016).

45. H. Patel, J. Manning, P. Ewels, M. U. Garcia, A. Peltzer, R. Hammarén, O. Botvinnik, A. Talbot, nf-core bot, F. Hanssen, G. Sturm, EladH1, M. Zepper, G. Burnett, D. Moreno, E. Greenberg, P. Vemuri, M. Binzer-Panchal, silviamorins, L. Pantano, R. Syme, G. Kelly, L. Sola, F. Krueger, M. Hörtenhuber, J. A. F. Yates, emmanuel-tan, G. Lichtenstein, E. Miller, J. Espinosa-Carrasco, nf-core/rnaseq: nf-core/rnaseq v3.27.0 - Vanadium Vulture. doi: 10.5281/zenodo.22918421 (2026).

46. P. A. Ewels, A. Peltzer, S. Fillinger, H. Patel, J. Alneberg, A. Wilm, M. U. Garcia, P. Di Tommaso, S. Nahnsen, The nf-core framework for community-curated bioinformatics pipelines. Nat. Biotechnol. 38, 276– 278 (2020).

47. P. Di Tommaso, M. Chatzou, E. W. Floden, P. P. Barja, E. Palumbo, C. Notredame, Nextflow enables reproducible computational workflows. Nat. Biotechnol. 35, 316–319 (2017).

48. F. Krueger, Trim Galore. doi: 10.5281/zenodo.21235981 (2026).

49. G. Pertea, M. Pertea, GFF Utilities: GffRead and GffCompare. F1000Research 9, ISCB Comm J-304 (2020).

50. B. Langmead, S. L. Salzberg, Fast gapped-read alignment with Bowtie 2. Nat. Methods 9, 357–359 (2012).

51. R. Patro, G. Duggal, M. I. Love, R. A. Irizarry, C. Kingsford, Salmon provides fast and bias-aware quantification of transcript expression. Nat. Methods 14, 417–419 (2017).

52. C. Soneson, M. I. Love, M. D. Robinson, Differential analyses for RNA-seq: transcript-level estimates improve gene-level inferences. F1000Research 4, 1521 (2015).

53. M. I. Love, W. Huber, S. Anders, Moderated estimation of fold change and dispersion for RNA-seq data with DESeq2. Genome Biol. 15, 550 (2014).

54. Y. Benjamini, Y. Hochberg, Controlling the False Discovery Rate: A Practical and Powerful Approach to Multiple Testing. J. R. Stat. Soc. Ser. B Methodol. 57, 289–300 (1995).

55. H. Wickham, Ggplot2: Elegant Graphics for Data Analysis (Springer International Publishing: Imprint: Springer, Cham, 2nd ed. 2016., 2016)Use R!

56. K. Slowikowski, ggrepel: Automatically Position Non-Overlapping Text Labels with “ggplot2.” (2026). 57. S. Kiontke, Y. Geisselbrecht, R. Pokorny et al., Crystal structures of an archaeal class II DNA photolyase and its complex with UV-damaged duplex DNA. EMBO J 30, 4437–4449 (2011).

58. Olson, K. D., C. W. McMahon, R. S. Wolfe, Photoactivation of the 2-(methylthio)ethanesulfonic acid reductase from Methanobacterium. Proc. Natl. Acad. Sci. U.S.A. 88, 4099–4103 (1991)

59. Lyon, E. J., S. Shima, G. Buurman, S. Chowdhuri, A. Batschauer, K. Steinbach, R. K. Thauer, UV-A/blue-light inactivation of the ‘metal-free’ hydrogenase (Hmd) from methanogenic archaea: The enzyme contains functional iron after all. Eur. J. Biochem. 271, 195–204 (2004).

